# NLRP3 links mitochondrial metabolic adaptation to endometrial decidualization and is dysregulated in recurrent implantation failure

**DOI:** 10.64898/2026.12.18.775070

**Authors:** B Negi, R Sharma, R Ponsankaran, S Patil, S Ahire, R Rana, I Hemrajani, L Nampoothiri, S Shyamal, D Modi

## Abstract

**Background:** Successful embryo implantation requires precise metabolic adaptation of the decidualizing endometrium in concert with tightly regulated innate immune signalling. Although the innate immune sensor NOD-like receptor family pyrin domain-containing 3 (NLRP3) is implicated in implantation, its physiological functions beyond canonical inflammasome signalling remain poorly understood.

**Methods:** NLRP3 expression was examined in the mouse uterus during early pregnancy. The effects of pharmacological NLRP3 inhibition using MCC950 on the endometrial transcriptome, mitochondrial respiratory chain activity, redox homeostasis, and the expression of decidualization-associated regulators were investigated. To assess the clinical relevance of these findings, human first-trimester decidual single-cell transcriptomic datasets and endometrial transcriptomes from women with recurrent implantation failure (RIF) were analysed.

**Results:** NLRP3 expression was dynamically regulated in the mouse uterus during early pregnancy. Pharmacological inhibition of NLRP3 with MCC950 markedly altered the endometrial transcriptome, with mitochondrial oxidative phosphorylation emerging as the most significantly affected biological process. NLRP3 inhibition altered NADH-dependent respiratory chain enzyme activity and disrupted cellular redox homeostasis. It also altered the expression of key decidualization regulators, including *Hoxa10*, *Wnt4*, *Msx1*, *Msx2*, and TWIST2, and STAT3, accompanied by defective decidual transformation. Analysis of human transcriptomic datasets revealed that an NLRP3-associated mitochondrial metabolic programme was enriched in inflammatory decidual stromal cells during normal pregnancy but significantly disrupted in the endometrium of women with RIF, alongside reduced NLRP3 expression.

**Conclusion:** These findings identify a previously unrecognised role for NLRP3 in mitochondrial metabolic adaptation during embryo implantation. Beyond its established role in inflammatory signalling, NLRP3 appears to link mitochondrial metabolism with developmental programmes supporting implantation. The disruption of this metabolic axis in RIF suggests that impaired NLRP3-associated mitochondrial adaptation may represent a previously unappreciated mechanism contributing to implantation failure.

## Background

Embryo implantation is a highly coordinated developmental process in which the receptive endometrium undergoes dynamic cellular and molecular transformations to support embryo attachment, invasion and the establishment of pregnancy. Central to this process is the decidualization of endometrial stromal cells, which acquire a specialized phenotype that supports embryo development and regulates the maternal response to the invading conceptus [1–3] . Decidualization involves extensive changes in cellular differentiation, tissue architecture, transcriptional programmes and metabolism. The success of implantation therefore depends not only on hormonal coordination and developmental signalling, but also on the ability of the endometrium to adapt its physiological state to the changing demands of early pregnancy [4–7] .

Implantation is accompanied by a tightly regulated inflammatory response that facilitates communication between maternal tissues and the embryo, promotes tissue remodelling and supports the early stages of placental development [8, 9] . However, this response must remain spatially and temporally controlled, as both inadequate and excessive inflammatory activity can compromise endometrial function and pregnancy establishment [2, 10–13] . Innate immune pathways are increasingly recognized as participants in reproductive tissue homeostasis, extending their relevance beyond host defence to the regulation of cellular differentiation and tissue remodelling [14–18]. An important unresolved question is how innate immune signalling contributes to the physiological programmes that enable endometrial stromal cells to undergo decidual transformation.

The NOD-like receptor family pyrin domain-containing 3 (NLRP3) is an intracellular innate immune sensor best known for its role in canonical inflammasome signalling. Following activation, NLRP3 assembles with the adaptor ASC and pro-caspase-1 to form an inflammasome complex, enabling caspase-1 activation and the processing of interleukin-1β and interleukin-18 [19, 20] . NLRP3 signalling is also closely associated with cellular metabolic state, mitochondrial homeostasis and redox regulation, reflecting the intimate relationship between innate immune responses and intracellular physiology [21, 22] . Although these functions have been studied extensively in immune cells and inflammatory disease, the physiological roles of NLRP3 in non-immune tissue compartments remain less well understood [19, 20, 23–25] . In particular, whether NLRP3 participates in tissue-specific developmental programmes independently of, or beyond, its established role in canonical inflammasome signalling remains an important question.

Emerging evidence implicates NLRP3 and inflammasome-associated pathways in female reproductive physiology, including endometrial function and embryo implantation [26–29] . We and others have previously reported that NLRP3 is expressed by the endometrial luminal epithelial cells and is essential for epithelial remodelling to allow embryo breaching for implantation [27, 30–32] . In addition, NLRP3 and the inflammasome machinery is also expressed by the endometrial stromal cells during implantation and is induced upon loss of HOXA10. Furthermore, the expression of NLRP3 needs to decrease as persistent NLRP3 and inflammasome activation is associated with pregnancy loss [10] . While these evidences point towards the involvement of NLRP3 in endometrium for implantation, the precise cellular distribution and physiological contribution of NLRP3 within the peri-implantation endometrium remain incompletely defined. Most importantly, beyond its established functions in inflammatory signalling it is not known whether NLRP3 has a role in coordinating the metabolic and developmental adaptations required for decidualization. This question is particularly relevant given the extensive metabolic remodelling accompanying decidual stromal differentiation and evidence linking altered mitochondrial metabolism with pregnancy loss [33–38] . While in other tissues NLRP3 inflammasome activity is negatively regulated by autophagy and positively regulated by reactive oxygen species (ROS), mitophagy/autophagy blockade leads to the accumulation of damaged, ROS-generating mitochondria, and this in turn activates the NLRP3 inflammasome [19, 21, 23, 24, 39] . Whether NLRP3 connects innate immune signalling to mitochondrial metabolic adaptation during decidualization, and whether this relationship is perturbed in the endometrium of women with RIF, has not been established.

Here, we investigated the spatiotemporal expression and physiological contribution of NLRP3 during mouse embryo implantation and examined the consequences of its pharmacological inhibition for the implantation-associated transcriptome, mitochondrial respiratory and antioxidant responses, and decidualization-associated developmental programmes. By integrating these findings with human decidual single-cell transcriptomic data and endometrial transcriptomes from women with RIF, we identify an association between NLRP3, mitochondrial metabolic adaptation and decidual stromal differentiation, and show that this molecular programme is altered in RIF.

## Materials and Methods

### Ethics statement and animal tissue collection

The use of animals was approved by the Institutional Animal Ethical Committee of ICMR–NIRWoH (project number 09/22). All animal experiments were conducted in accordance with the relevant institutional guidelines and regulations. Adult female C57BL/6 mice (6–8 weeks old), maintained in the experimental animal facility at ICMR-NIRWoH, were mated with males of proven fertility. The day on which a vaginal plug was observed was designated gestational day 1 (D1). Uteri were collected in the afternoon (12:00 h) on gestational days 5-7. These time points encompass the peri-implantation period, including the receptive phase, apposition, and implantation in mice [40]. Sample sizes were determined with reference to previous studies [10, 32, 40].

## Experimental design and treatment groups

Randomly selected vaginal plug positive mice treated with intraperitoneal injection of MCC950 (10 mg/kg; 5.38120, Sigma-Aldrich St. Louis, MO, USA) dissolved in sterile water. Injections were given at 09:00 h on gestational days 4 and 5. For total RNA-sequencing, uterine tissues were collected day 5 after 6 h of the last dose (15:00 h). For decidualization MCC950 treatment was on day 4, day 5 and day 6 morning (09.00 h) and the uterine tissues were collected 6 h after administering the last dose. The number of implantation sites were calculated on day 6 of dissection to observe the fertility profile upon MCC950 administration. Control animals in parallel received equal volume of sterile water. The dose and timings were chosen based on pharmacokinetics of MCC950 and is shown to inhibit NLRP3 activity in multiple other systems in mice [25, 32, 41, 42] .

## Histology and Immunofluorescence

Uteri were fixed in 4% paraformaldehyde (Sigma-Aldrich), embedded in paraffin, and sectioned. For histological evaluation, sections were stained with hematoxylin and eosin (H & E; HiMedia, Mumbai, Maharashtra, India) as described previously [43].

Immunofluorescence (IF) was performed on paraffin-embedded uterine sections using a commercial detection kit (Biotium, Fremont, CA, USA), according to a previously described protocol [40] . The antibodies used and their optimized working dilutions are listed in Supplementary Table 1. Briefly, sections were deparaffinized and subjected to heat-induced antigen retrieval in Tris–EDTA buffer (10 mM, pH 9.0) at 90 °C for 30 min. Sections were then blocked with 5% bovine serum albumin (BSA; Sigma-Aldrich) and incubated with the appropriate primary antibody overnight at 4 °C. After washing, sections were incubated with an HRP-conjugated secondary antibody, followed by tyramide signal amplification (TSA)-conjugated fluorophores for signal detection. Nuclei were counterstained with DAPI (Sigma-Aldrich), and the sections were mounted using EverBrite™ Hardset Mounting Medium (Biotium).

Images were acquired using an inverted fluorescence microscope equipped with an sCMOS camera (Leica Microsystems DMi8, Wetzlar, Germany) or Operetta CLS- High Content Analysis System (Revvity, Waltham, MA, USA). Images were analysed and fluorescence intensity was quantified using LAS X software (Leica Microsystems) or Harmony 5.1 software. Regions of interest (ROIs) were selected from independent areas in non-consecutive sections, and the intensity of the target signal was measured.

## Western blot

Uterine tissues were collected and homogenized in RIPA buffer (R0278, Sigma-Aldrich) supplemented with Complete protease inhibitor cocktail (11697498001; Roche, Germany). Protein concentrations were determined using a bicinchoninic acid (BCA) assay kit (ML178; HiMedia), and 20 μg of protein was loaded per lane. Western blotting was performed as detailed earlier[44] . Proteins were separated by SDS-polyacrylamide gel electrophoresis and transferred to nitrocellulose membranes (88018, Thermo scientific). Membranes were blocked in 5% BSA and incubated overnight with rabbit polyclonal anti-NLRP3 antibody (1:500; A5652, ABclonal, Woburn, MA, USA) or rabbit monoclonal anti-β-actin antibody (1:1,000; sc-4778, Santa Cruz).

After washing, membranes were incubated with HRP-conjugated goat anti-rabbit secondary antibody (1:10000; AS014, ABclonal). Chemiluminescent signal was developed by incubating the membranes Western BLoT Chemiluminescence HRP Substrate (T7104A, Takara), and protein bands were visualized using a ChemiDoc imaging system (Bio-Rad). Band intensities were quantified using ImageJ (v1.36b), and normalized target-protein levels were calculated relative to β-actin.

## RNA extraction and Real-time PCR

Total RNA was extracted from tissue using TRIzol reagent (15596026, Invitrogen), and complementary DNA (cDNA) was synthesized using a commercial kit (4374966, Applied Biosystems, Foster City, CA, USA). Real-time quantitative PCR was performed using Eva Green Supermix (1725201, Bio-Rad Laboratories) on a CFX96 Real-Time PCR System (Bio-Rad), following the previously described protocol [45] . Gene expression was normalized to 18S rRNA. Primer sequences, annealing temperatures, and amplicon sizes are provided in Supplementary Table 1.

## Bulk RNA-sequencing

Uteri from control and treated animals were collected in RNAlater on the afternoon of gestational day 5 and submitted to Bionivid Technology (Bengaluru, India) for RNA-sequencing (RNA-seq). RNA samples with RNA integrity number (RIN) values greater than 9 were used for library preparation. Poly(A)-selected, RNA-seq libraries were prepared using the NEBNext® Ultra™ II Directional RNA Library Prep Kit (E7760S, (New England Biolabs, Ipswich, MA, USA). Paired-end sequencing (151 bp) was performed on an Illumina NovaSeq 6000 platform, generating 22-25 million reads per sample.

## RNA-seq data processing, analysis and visualization

We used inhouse developed Python pipeline RNASac for RNA-seq analysis. Low-quality reads were trimmed before downstream analysis, and the sequence reads were aligned to the mouse reference genome (GRCm38). Raw read counts were generated using feature counts, and differential gene expression was analyzed using edgeR. Differentially expressed genes (DEGs) were defined as genes with an absolute log2 fold change of > 0.5 and an FDR-adjusted P value < 0.05. Gene Ontology and Gene Set Enrichment Analysis (GSEA) was performed using WebGestalt. Heatmaps, volcano plots, and bubble plots were generated in R using the ggplot2 and SRPlot packages. Protein-protein interaction (PPI) networks were constructed in STRING and visualized using Cytoscape (v3.10.5).

## Measurement of NADH-dependent respiratory chain enzyme activity

Uterine tissue was homogenized to prepare a 10% (w/v) tissue homogenate in buffer containing 250 mM sucrose (pH 7.4). The homogenate was centrifuged at 600 × g for 10 min at 4 °C. The resulting supernatant was used for respiratory-chain enzyme analysis according to the published method with necessary modifications [46] . All assays were performed in duplicate.

NADH-dependent respiratory chain enzyme activity was assessed by adding 40 μg of uterine tissue protein to a reaction mixture containing 100 μL potassium phosphate buffer (0.5 M, pH 7.5), 60 μL fatty acid-free BSA (50 mg/mL), 30 μL KCN (10 nM), and 10 μL NADH (10 mM). Baseline absorbance was recorded at 340 nm for 2 min using a UV–visible spectrophotometer. The reaction was initiated by adding 6 μL ubiquinone (10 mM), and the decrease in absorbance was monitored for a further 2 min. All the reagents were procured from Sigma.

## Analysis of single-cell RNA-Seq data

Publicly available Smart-seq2-derived single cell RNA-Seq data of human first-trimester decidua was reanalyzed [47] . The dataset was processed using Cell Ranger (v9.0.1) and analyzed with Seurat (v5.3.0). IGFBP6+ decidual stromal cells were identified and clustered to examine the expression patterns of genes of interest. Following dimensionality reduction by uniform manifold approximation and projection (UMAP), the cells segregated into three clusters, designated ds1, ds2, and ds3. Module score was calculated for each cell based on the expression of the differentially expressed gene signature using seurat’s ‘AddModuleScore’ function.

### Gene expression analysis in endometrium of women with Recurrent Implantation Failure

To determine the expression of genes of interest in women with Recurrent Implantation Failure bulk RNA-seq data from five independent studies were selected [48–52]. The inclusion criteria for datasets were mid-luteal (LH + 6 to LH + 9) endometrial biopsies from regularly cycling women aged 24-44 years who had not received hormonal treatment for at least two months. Control samples included women with proven fertility with at least one previous live birth and with no history of miscarriage. In these studies, RIF was defined as women who failed to achieve a clinical pregnancy after at least 3 or 4 good quality embryo transfers. Women with chromosomal abnormalities, uterine abnormalities, autoimmune disorders, abnormal thyroid function, intrauterine adhesions, intrauterine devices in situ, serious systemic diseases, or other known causes affecting endometrial receptivity were excluded. Raw FASTQ files were subjected to quality assessment using FASTQC, followed by adapter and low-quality read trimming. High-quality reads were aligned to the human genome (GRCh38) using STAR, quantified with GENCODE v45 annotations, and normalized to transcripts per million (TPM) for downstream analyses. DEGs analysis was performed using edgeR.

## Statistical analysis

Data are presented as mean ± standard deviation (SD). Statistical analyses were performed using two tailed Mann-Whitney test or one-way analysis of variance (ANOVA), as appropriate, in GraphPad Prism (v8). A p value < 0.05 was considered statistically significant.

## Results

### NLRP3 is selectively induced in decidual stromal cells during embryo implantation

To define the spatiotemporal expression pattern of NLRP3 during early pregnancy, we first examined its expression in the mouse uterus during the peri-implantation period. Quantitative RT-PCR demonstrated that as compared to controls and day 5 of pregnancy there was a significant increase (p value <0.05) in *Nlrp3* transcript abundance on day 6 of pregnancy (Fig. 1A, n=3 animal per time point). On day 7 the mRNA levels of *Nlrp3* declined and the levels were significantly lower (***p<0.001) than non-pregnant controls. Immunoreactive NLRP3 was detected by Western blotting at the expected molecular weight of ∼120 kDa in all the uterine lysates tested (Fig. 1B). As compared to non-pregnant controls, there was an increase in NLRP3 levels on Day 5 but this increase was not significant, the levels further increased on Day 6 and these differences where statistically significant (Fig. 1 C, **p<0.01, n=3 per time point). On day 7, the levels of NLRP3 decreased and the levels were comparable to those observed on day 5 (Fig. 1C, n=3 animals per time point). These results indicate that NLRP3 expression is dynamically regulated during implantation.

**Figure 1.**
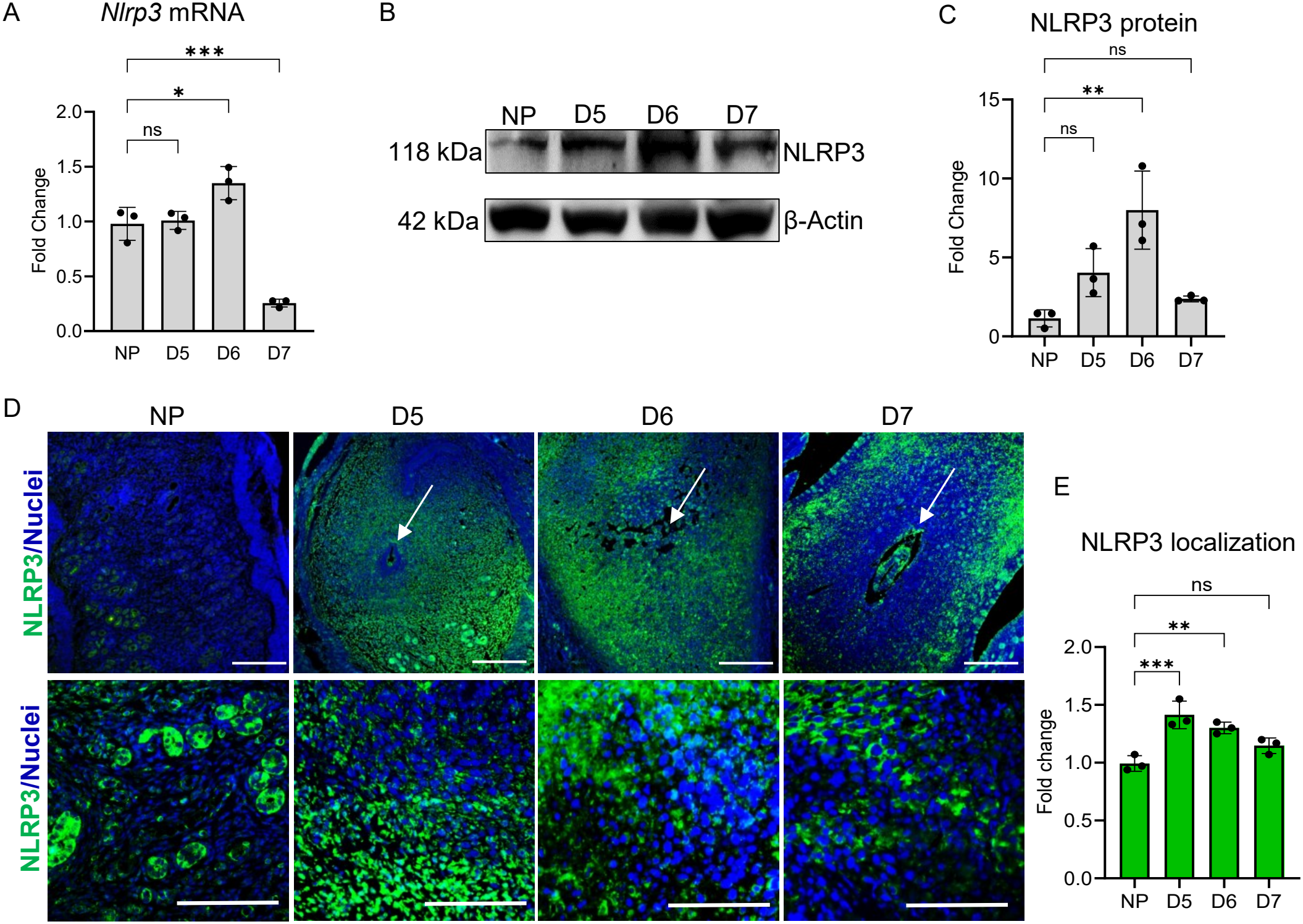
Expression of NLRP3 in the mouse endometrium during embryo implantation. A. *Nlrp3* mRNA levels normalized to *18S* rRNA in the endometrium at different stages of implantation. B. Western blot analysis of NLRP3 and β-actin in the endometrium during implantation. C. Quantification of NLRP3 protein levels normalized to β-actin. D. Immunolocalization of NLRP3 at implantation sites during implantation; the arrow indicates the embryo. E. Quantification of NLRP3 fluorescence intensity. Samples were obtained from non-pregnant (NP) uteri at diestrus and from pregnant uteri on gestational days 5-7 (D5-D7), with the day of vaginal plug detection designated as day 1. Quantitative data are expressed as fold change relative to NP controls and presented as mean ± SD. Statistical comparisons were performed using ordinary one-way ANOVA followed by Šídák’s multiple-comparisons test. ns, not significant; *P < 0.05, **P < 0.01, ***P < 0.001. n = 3 animals per time point. Scale bar, 50 μm.

To localize NLRP3, we performed immunofluorescence on sections of the endometrium during implantation (Fig. 1D). The results revealed that NLRP3 was not uniformly distributed throughout the uterus. In the non-pregnant state, NLRP3 signals were detected in the epithelial cells and the stroma had negligible expression. However, on days 5-7 NLRP3 expression was predominantly localized to the decidualized stromal cells surrounding the implanted embryo. Quantitative analysis of the immunofluorescent signals (n= 3 biological replicates per time point and at least 3 implantation sites per animal analysed) demonstrated a significant increase in NLRP3 in the decidual stromal cells on Day 5 (***p<0.001) and day 6 (**p<0.01) of implantation as compared to non-pregnant controls. On day 7 the levels of NLRP3 declined were comparable to non-pregnant controls. This induction was specific to decidual cells as stromal cells in the inter-implantation regions, which had not undergone decidual transformation, exhibited little or no detectable NLRP3 expression (Supplementary Figure S1).

The negative control (without primary antibody) did not show any immunoreactivity (Supplementary Figure S1). Furthermore, in the Day 7 implantation sites the NLPR3 staining in the embryos is relatively high implying its independent regulation in the decidual zone and not a generalized suppression. The negative control (without primary antibody) did not show any immunoreactivity (Supplementary Figure S1) indicating the specificity of the immunoreactivity.

These findings demonstrate that NLRP3 is dynamically regulated and is spatially restricted to the decidualized stroma during implantation.

## Transient inhibition of NLRP3 rapidly reprograms the implantation-associated transcriptome

To investigate the molecular programs regulated by NLRP3 during early implantation, pregnant mice on day 4 and 5 at 09:00 h were treated with MCC950 and 6 h later (15:00 h) the uterine tissues were collected. MCC950 is a specific inhibitor that binds directly to the NACHT domain of NLRP3 and blocks ATP hydrolysis and keeping it in an inactive conformation to prevent ASC oligomerization and inflammasome assembly. Controls that received water were also collected at the time (n=3 biological replicates for controls and treated groups). RNA from the whole uterine tissue was subjected to whole-transcriptome sequencing (Fig. 2A). Differential expression analysis identified 511 significantly dysregulated genes comprising 259 upregulated and 252 downregulated transcripts following MCC950 treatment (Fig. 2B). Hierarchical clustering of differentially expressed genes demonstrated a distinct transcriptional signature in MCC950-treated implantation sites compared with vehicle-treated controls (Fig. 2C). These results indicate that inhibition of NLRP3 rapidly remodels the implantation-associated transcriptome (Fig. 2C).

**Figure 2.**
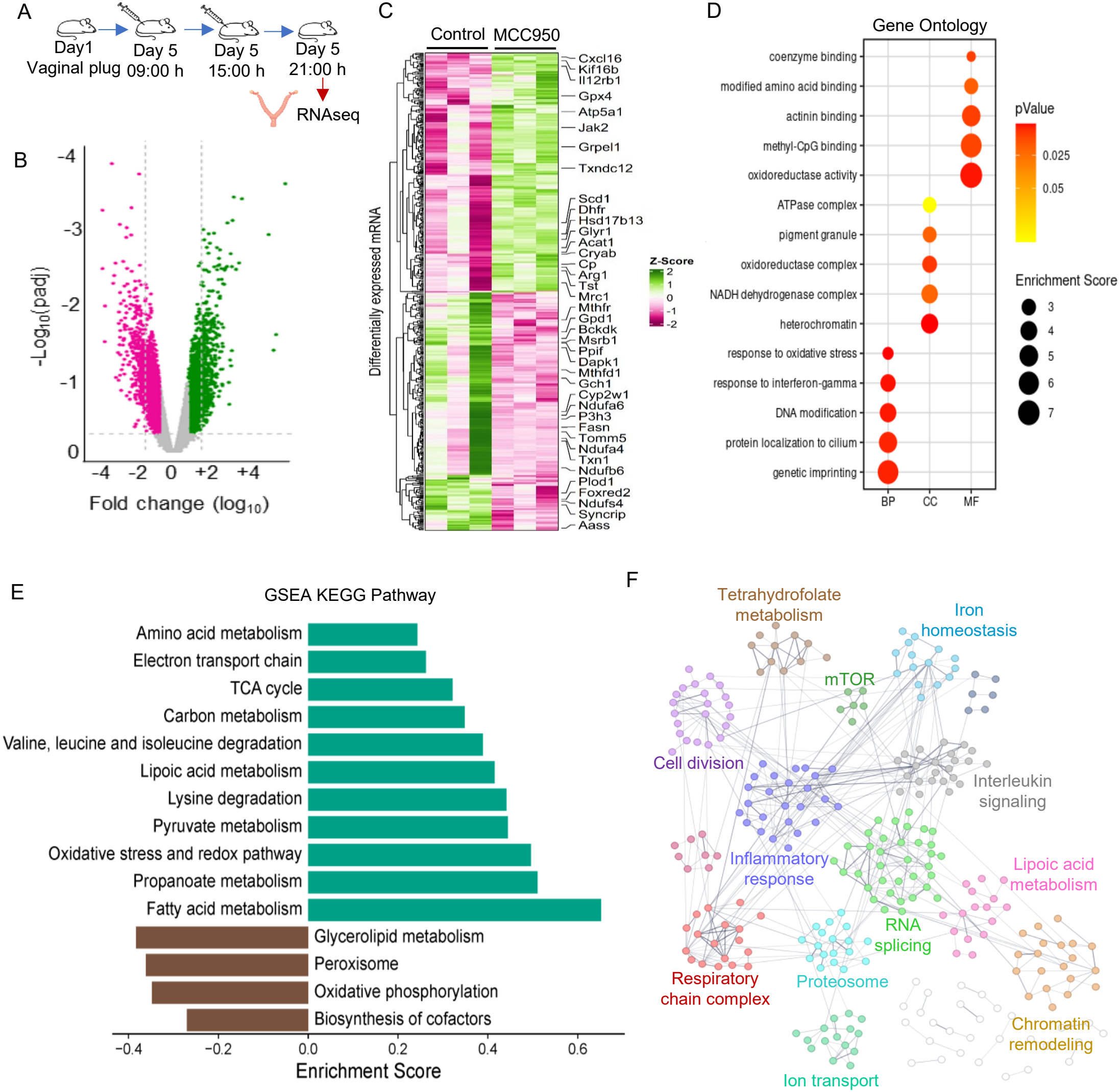
Effect of NLRP3 inhibition on the endometrial transcriptome during embryo implantation. A. Experimental scheme. B. Volcano plot showing differentially expressed genes between control and MCC950-treated animals on gestational day 5. C. Heat map of differentially expressed genes in control and MCC950-treated groups (n = 3 animals per group). D. Gene Ontology (GO) enrichment analysis of differentially expressed genes, showing biological process (BP), cellular component (CC), and molecular function (MF) categories. E. Gene Set Enrichment Analysis (GSEA) of the top 10 Kyoto Encyclopedia of Genes and Genomes (KEGG) pathways. F. STRING protein–protein interaction (PPI) network of differentially expressed genes (confidence score, 0.4; Leiden resolution, 1).

To obtain functional insight into these transcriptional changes, Gene Ontology, Gene Set Enrichment Analysis (GSEA), signalling pathway enrichment (Panther) and transcription factor enrichment analyses were performed. Gene Ontology enrichment analysis revealed that the most significantly affected biological processes, cellular component and Molecular Functions were associated with mitochondrial metabolism, including oxidative phosphorylation, electron transport chain activity, NADH dehydrogenase and mitochondrial ATP synthesis (Fig 2D). Gene Set Enrichment Analysis further demonstrated negative enrichment of oxidative phosphorylation related gene sets following MCC950 treatment while amino acid metabolism, oxidative stress and TCA cycle related gene sets were positively enriched (Fig. 2E). STRING protein–protein interaction (PPI) network analysis was performed on the differentially expressed genes to identify functionally associated molecular networks following NLRP3 inhibition. Of the 511 input entries, 502 were mapped to the STRING database and analysed using a minimum interaction confidence score of 0.4. Leiden community detection at a resolution of 1 identified 13 clusters containing more than three nodes. Functional interpretation of these clusters revealed diverse biological modules associated with mitochondrial respiration, inflammatory responses, cellular metabolism and chromatin remodelling (Fig. 2F).

The differentially expressed genes were significantly enriched in multiple signal transduction pathways including JAK-STAT signalling, interferon gamma and WNT signalling pathways (Supplementary Figure S2.A) that are known to be involved in embryo implantation and decidualization [4, 53–56] . Consistent with these observations, transcription factor enrichment analysis identified several regulators associated with endometrial differentiation and implantation, including *Esr1*, *Klf4*, *Stat1* and *Stat3* (Supplementary Figure S2.B) [10, 40, 44, 55]. Collectively, these findings demonstrate that inhibition of NLRP3 is sufficient to rapidly reprogram multiple molecular networks governing implantation-associated decidualization.

## NLRP3 inhibition is associated with mitochondrial metabolic and antioxidant remodelling during embryo implantation

Given the prominent enrichment of metabolic pathways following transient NLRP3 inhibition, we next sought to determine whether NLRP3 directly influences mitochondrial function during implantation. Protein-protein interaction analysis of differentially expressed genes associated with oxidative phosphorylation and NADH dehydrogenase activity identified a highly interconnected mitochondrial network centred on components of respiratory Complex I, suggesting coordinated regulation of mitochondrial energy metabolism by NLRP3 (Fig. 3B).

**Figure 3.**
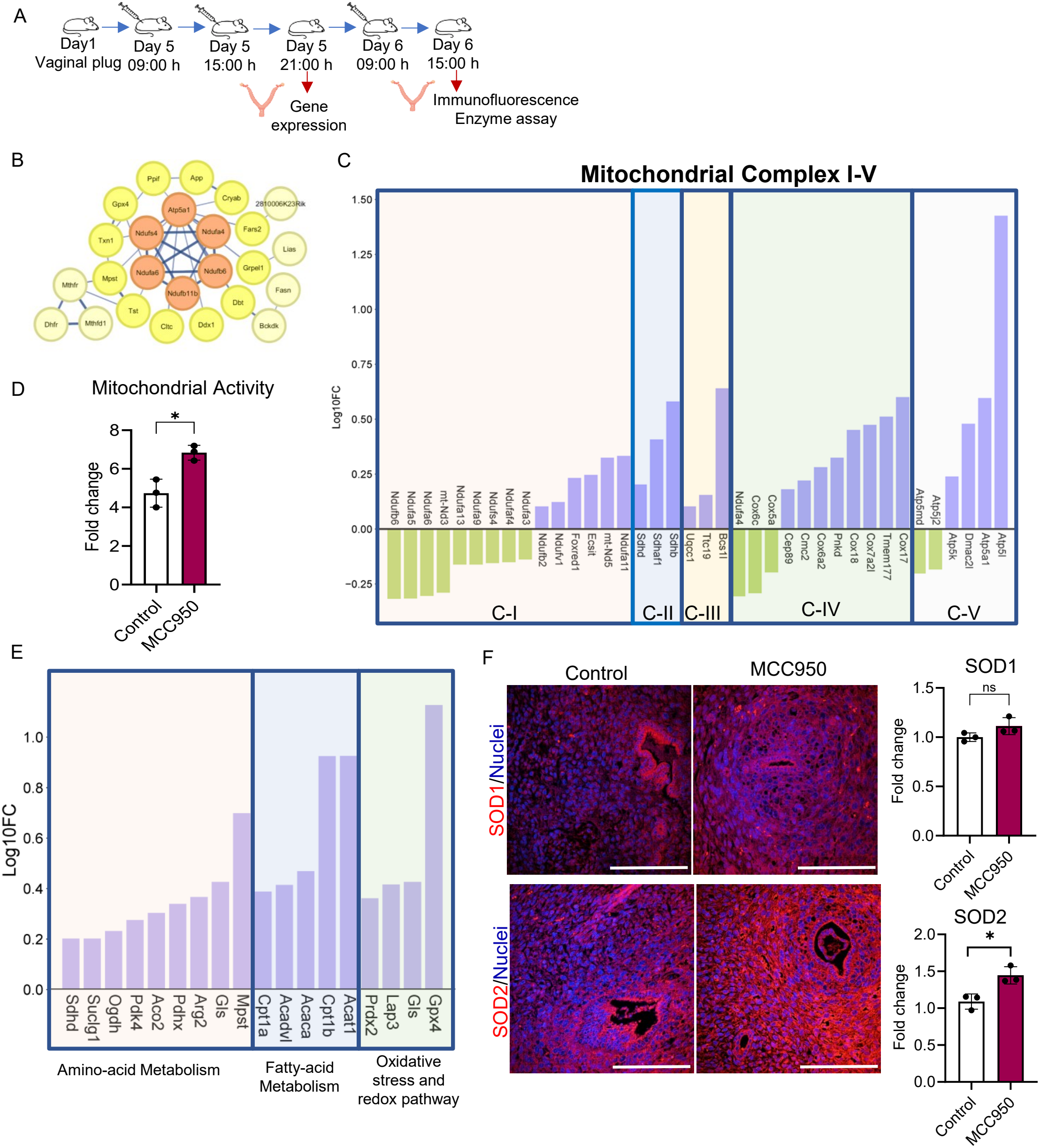
Effect of NLRP3 inhibition on mitochondrial activity during embryo implantation. A. Experimental scheme. B. Protein–protein interaction (PPI) network of differentially expressed genes enriched in Gene Ontology (GO) terms associated with oxidative phosphorylation and NADH dehydrogenase activity. C. Transcript levels of genes associated with mitochondrial respiratory-chain complexes on gestational day 5, presented as the mean _log2_ fold change (log2FC) between control and MCC950-treated animals. D. Mitochondrial complex I activity in control and MCC950-treated animals on gestational day 6. E. Expression of genes associated with metabolic processes and oxidative-stress pathways in response to MCC950 treatment, presented as the mean log2FC between control and MCC950-treated animals. F. Immunofluorescence localization and quantification of SOD1 and SOD2 in control and MCC950-treated animals on gestational day 6. Quantitative data are expressed as fold change relative to vehicle-treated controls and presented as mean ± SD. Statistical comparisons were performed using the Mann-Whitney test; *P < 0.05. n = 3 animals per group per time point. Scale bar, 50 μm.

We next examined whether NLRP3 inhibition altered the expression of genes involved in mitochondrial respiratory function. As compared to controls on day 5 we observed that the mRNA levels of multiple *Nduf* family members encoding subunits of respiratory Complex I were downregulated while some of the others remained unchanged following MCC950 treatment. The mRNA levels of genes involved in complex II and II remained unchanged while some genes of the complex IV and V were downregulated upon MCC950 treatment. In contrast, of the members of the complex V were marginally higher than controls, *Atp5a1*, encodes a catalytic subunit of ATP synthase (Complex V), was significantly increased (Fig. 3C) in the MCC950 treatment group. To determine whether these transcriptional alterations were accompanied by changes in mitochondrial enzyme function, NADH-dependent respiratory chain enzyme activity was quantified using a spectrophotometric enzymatic assay. MCC950-treated implantation sites exhibited a modest but significant increase in enzyme activity compared with vehicle-treated controls (Fig. 3D). These observations imply that NLRP3 is involved in selective remodelling of the mitochondrial respiratory machinery during decidualization.

Amongst the positively enriched KEGG pathways, GSEA analysis revealed enrichment of oxidative stress and redox pathway (Fig. 2E). We observed that the expression of genes associated with oxidative stress were increased upon MCC treatment (Fig. 3E). To test the status of oxidative stress, we immunolocalized the levels of Superoxide Dismutase (SOD 1 and 2) in the endometrial sections of control and MCC950-treated animals on Day 6 of implantation (Fig. 3F). In the control animals on Day 6 of pregnancy, SOD1 was detected juxtaposed to the embryo in the implantation sites with minimal expression in the surrounding stroma, while SOD 2 was broadly detected in the decidualizing endometrial stroma. In comparison to controls, NLRP3 treatment led to a marginal but a non-significant increase in SOD1 reactivity, the SOD 2 levels increased in the stromal-decidual cells. The increase in SOD2 was 1.5-fold over controls and this increase was significantly different (n=3 animals per group *p<0.05).

## NLRP3 inhibition alters decidualization-associated gene expression and signalling during embryo implantation

To investigate whether the mitochondrial changes observed following MCC950 treatment were accompanied by alterations in implantation and decidualization process, the animals were treated with MCC950 and the uteri were harvested as per the scheme in Fig 4A. To check the effect of MCC950 treatment on fertility profile, the implantation sites of both control and MCC950-treated group were counted on day 6 of gestation. Compared to controls, the implantation sites were significantly reduced in the MCC950 treated animals (n=5 animals per group, **p<0.01, Fig. 4B). Histological examination (n=3 animals per group) revealed differences in uterine tissue morphology between control and MCC950-treated animals at both time points (Fig. 4C-D). On day 5, as expected in the control animals the embryos were apposed on the uterine lumen marking initiation of adhesion, while in the MCC950-treated animals the embryo barely apposed and in most sections, they were seen free floating in the lumen. On day 6 in the control group, the embryos breached the epithelium and were completely embedded in the stroma while in most MCC950-treated animals the epithelium of the implantation sites was retained and the embryos did not invade the endometrial bed. On day 6 in the control animals the implantations had a dense decidual zone composed of large, closely packed, polyhedral cells with pale-staining, vesicular nuclei and abundant basophilic or amphophilic cytoplasm. In contrast in the MCC950-treated animals the stromal cells were smaller, spindle-shaped and darkly stained and appeared undifferentiated (Fig. 4C-D). These observations suggesting altered uterine remodelling following NLRP3 inhibition.

**Figure 4.**
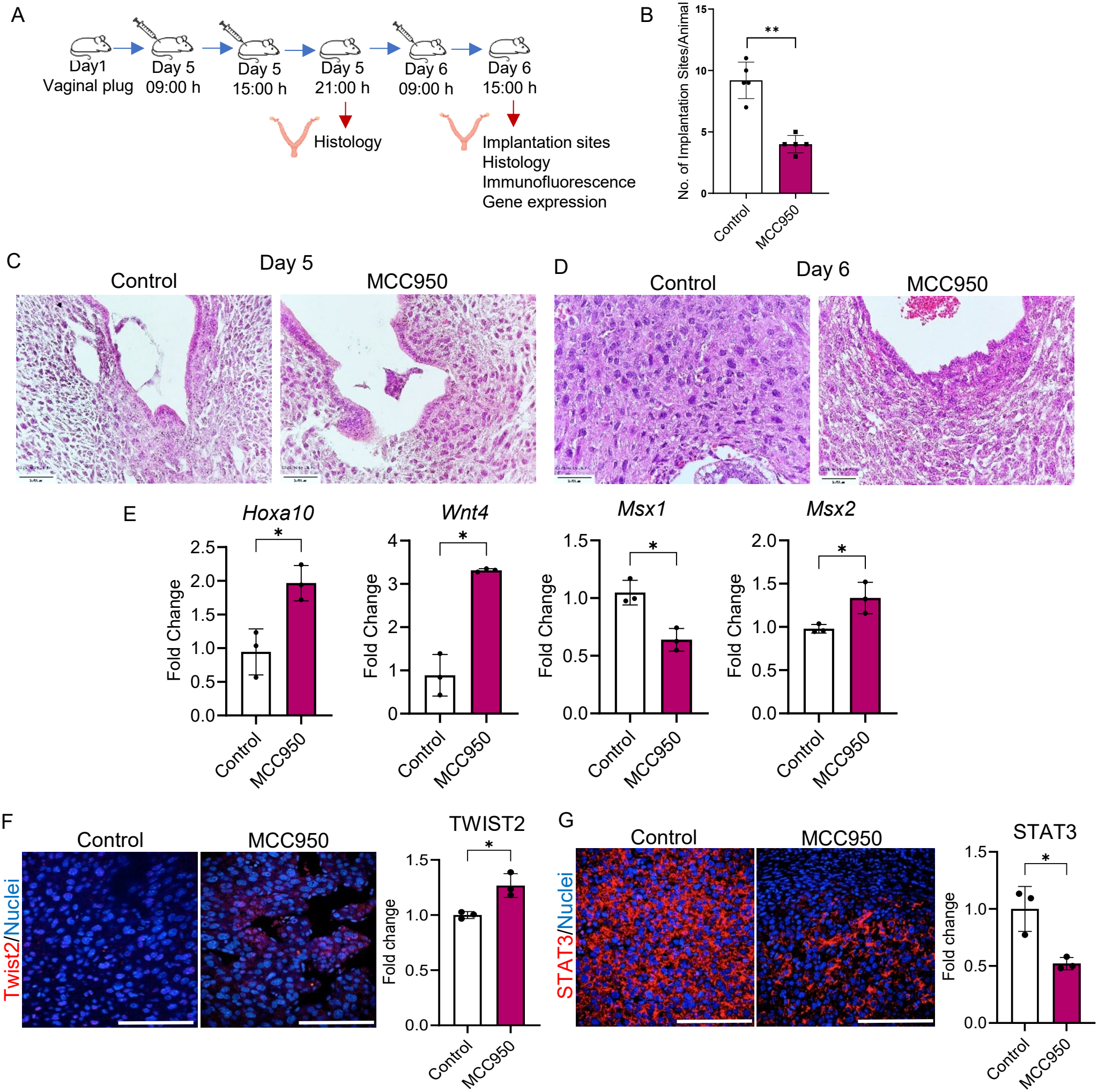
Effect of NLRP3 inhibition on decidualization during embryo implantation. A. Experimental scheme. B. Number of implantation sites/animal in control (n=5) and MCC950 treated group (n=5) on gestational day 6. Uterine histology on gestational day 5 (C) and day 6 (D), in control and MCC950-treated animals. D. mRNA levels of decidualization-associated genes in control and MCC950-treated animals on gestational day 6. Immunofluorescence localization and quantification of TWIST2 (F) and STAT3 (G) in control and MCC950-treated animals on gestational day 6. Quantitative data are expressed as fold change relative to vehicle-treated controls and presented as mean ± SD. Statistical comparisons were performed using the Mann-Whitney test; *P < 0.05. n = 3 animals per group per time point. Scale bars, 200 μm for histology (C, D) and 50 μm for immunofluorescence (F, G).

Since the morphological changes were suggestive of defective decidualization, we analysed the expression of key genes associated with stromal cell differentiation. As compared to controls, upon MCC950 treatment, the expression of *Hoxa10*, *Wnt4* and *Msx2* was significantly increased, whereas *Msx1* expression decreased significantly (Fig. 4E, *p<0.05, n=3 animals per group). We also examined the expression of selected genes associated with decidualization in the RNA-seq data of the day 5 pregnant animals. The levels of some transcription factors, secretory molecules such as growth factors and cytokines, extracellular matrix (ECM) proteins, angiogenesis factors and cell cycle genes were differentially expressed (Supplementary Fig. 3). These results indicate that MCC950 treatment alters decidualization including stromal cell differentiation, ECM remodelling and angiogenesis.

As TWIST2 and STAT3 are essential for decidualization we performed immunofluorescence analysis of these two markers in the decidua of day 6 control and MCC950-treated mice. The results revealed that as compared to controls there was an increase in TWIST2 signals while the STAT3 signals were lower in the uteri of MCC950-treated animals (Fig. 4F-G). The differences in the level of these two markers were statistically significant (*p<0.05, n=3 biological replicates and at least 3 independent decidual regions/animal). The opposing changes in these markers further indicate that NLRP3 inhibition is accompanied by changes in decidualization-associated cellular responses and signalling.

Together with the mitochondrial findings in Fig. 3, these results show that MCC950 treatment is associated with changes in mitochondrial respiratory-chain gene expression, increased NADH-dependent respiratory-chain enzyme activity and SOD2 immunoreactivity, alongside altered expression of decidualization-associated genes and proteins and suggest that NLRP3 regulates mitochondrial metabolic and antioxidant responses occur in parallel with changes in the uterine programme supporting embryo implantation.

## NLRP3-associated mitochondrial gene signature is altered across human decidual stromal cell states

To examine the human relevance of the mitochondrial changes identified following NLRP3 inhibition in mice, we analysed publicly available single-cell transcriptomic data from first-trimester human decidual stromal cells. In the single-cell dataset, 375 IGFBP6-positive decidual stromal cells were classified into three transcriptionally distinct clusters, designated ds1, ds2 and ds3 (Fig. 5A). Projection of the NLRP3-associated mitochondrial gene signature onto the UMAP revealed differences in its distribution across these cell populations (Fig. 5B). Module-score analysis demonstrated significant differences between the clusters, with ds2 displaying the highest mean module score and ds3 the lowest (Fig. 5C–D). Previous studies by us and others have implicated this cluster to be associated with inflammatory decidual cells [10, 13] . These findings indicate that the mitochondrial gene signature identified in the mouse study is not uniformly represented across human decidual stromal cell states, suggesting that its expression varies with cellular heterogeneity at the maternal-fetal interface.

**Figure 5.**
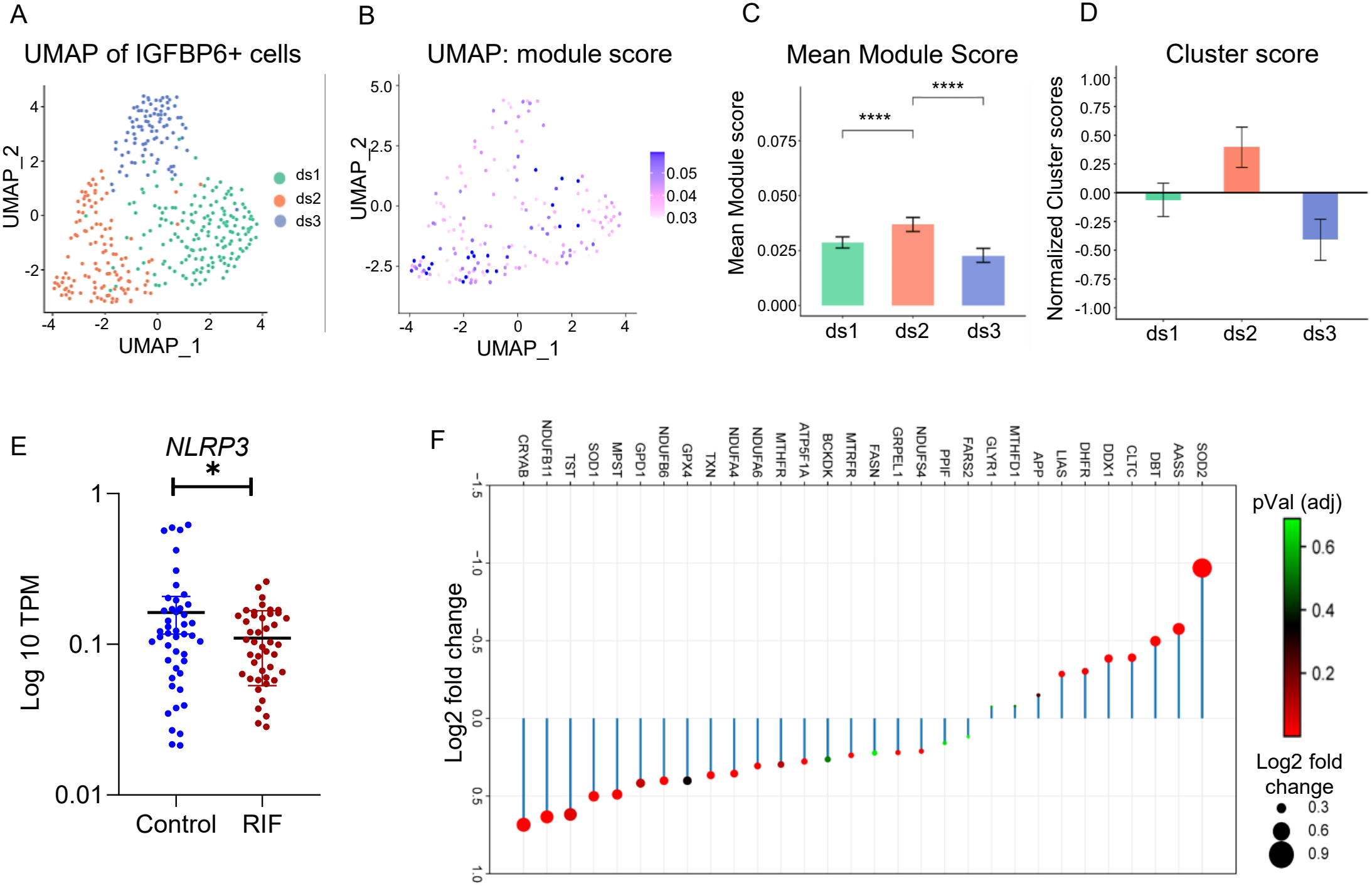
NLRP3-associated mitochondrial gene signature varies across human decidual stromal cells and is altered in endometrium of women with recurrent implantation failure. A. UMAP representation of 375 IGFBP6-positive (IGFBP6+) decidual stromal cells from the European Nucleotide Archive dataset E-MTAB-6678. B. Module scores for NLRP3-associated mitochondrial genes projected onto the UMAP. C. Mean module scores in the ds1, ds2, and ds3 clusters. D. Normalized cluster scores across the ds1, ds2, and ds3 clusters. E. *NLRP3* mRNA levels in endometrial biopsies from controls (n = 46) and women with recurrent implantation failure (RIF; n = 44). F. Expression of NLRP3-associated mitochondrial genes in endometrial samples from controls (n = 46) and women with RIF (n = 44). Control and RIF data were obtained from publicly available RNA-sequencing datasets.

## Altered expression of *NLRP3* and mitochondrial genes in endometrium of women with recurrent implantation failure

We next examined the expression of *NLRP3* in endometrial transcriptomic datasets from women with recurrent implantation failure (RIF). *NLRP3* mRNA levels were significantly lower in the RIF group as compared to controls (Fig. 5E). Furthermore, analysis of the *NLRP3-*associated mitochondrial gene set revealed differential expression of multiple genes with some genes showing higher expression while others having reduced expression compared to controls (Fig. 5F). These observations suggest that recurrent implantation failure is associated with altered expression of *NLRP3* alongside a broader alteration in mitochondrial gene-expression signature.

## Discussion

Embryo implantation requires a precisely coordinated response from the endometrium, involving spatially restricted immune signalling and extensive stromal transformation. Our findings identify NLRP3 as a dynamically regulated component of this response, with a striking localization pattern during the peri-implantation period. Whereas NLRP3 immunoreactivity was predominantly in epithelial cells in the non-pregnant uterus, its expression during implantation was enriched in the decidualized stromal cells surrounding the implanted embryo. Importantly, stromal cells in the inter-implantation regions, which had not undergone decidual transformation, showed little or no detectable NLRP3 expression. This spatial restriction suggests that NLRP3 induction is associated with the decidual state rather than representing a generalized response to pregnancy. Although NLRP3 is best characterized as an innate immune sensor [19, 27] , its selective enrichment in decidualized stroma raises the possibility that it participates in the physiological adaptation of these cells. This distinction is relevant because decidual stromal cells are not simply structural components of the implantation site; they undergo extensive differentiation to establish a specialized maternal environment that supports embryo development. The observed expression pattern therefore provides a basis for investigating NLRP3 as a potential regulator of decidual function beyond its established role in inflammatory signalling.

To address this, we chose to disrupt NLRP3 activity using specific inhibitor MCC950 that has been extensively used experimentally [25, 30, 57, 58] . We observed that exposure to MCC950 during early time points in implantation was sufficient to produce a distinct transcriptional profile change in the uterus. Previous studies have demonstrated significant alterations in inflammatory pathways in several tissues including the uterus in response to NLRP3 inhibition [30, 32]. However, herein beyond inflammatory responses, functional enrichment analysis identified enrichment of multiple affected biological processes and signalling networks, including mitochondrial respiration, cellular metabolism, and chromatin remodelling in response to NLPR3 inhibition. Pathways involving interferon gamma, WNT and JAK-STAT, together with transcriptional regulators associated with endometrial differentiation, were also represented among the affected programmes. These findings suggest that NLRP3-associated signalling is linked to multiple interconnected processes that shape the implantation-associated endometrial response, prompting us to examine the metabolic programmes that may connect these molecular changes to decidual differentiation.

Previous investigations of the relationship between NLRP3 and mitochondria have predominantly examined how mitochondrial perturbations, including changes in reactive oxygen species and mitochondrial homeostasis, contribute to NLRP3 inflammasome activation [23, 59, 60] . However herein we observed a significant enrichment of mitochondrial pathways and oxidative stress enriched in the uteri of animals exposed to MCC950. These findings raise a complementary possibility that NLRP3 activity may also influence mitochondrial metabolic adaptation in a physiological tissue context. Following MCC950 treatment, oxidative phosphorylation and electron transport chain-associated gene sets were negatively enriched, with multiple transcripts encoding NADH dehydrogenase subunits of complex 1 showing reduced expression. However, this response was not uniform across the respiratory chain, as the expression of multiple members of the other respiratory chain complex including *Atp5a1* increased. Moreover, the biochemical assay demonstrated an increase in the measured NADH-dependent respiratory enzyme activity. These findings argue against interpreting NLRP3 inhibition leading to a global suppression of mitochondrial function, and suggest the possibility of selective remodelling of mitochondrial respiratory machinery, potentially involving compensatory responses to altered metabolic regulation. The accompanying increase in expression of genes involved in oxidative stress and increased SOD2 immunoreactivity further suggests that mitochondrial antioxidant responses are modified following NLRP3 inhibition. Whether these changes reflect compensation for altered respiratory-chain regulation, a shift in cellular metabolic requirements, or a combination of these responses remains to be determined. Nevertheless, the findings expand the potential relationship between NLRP3 and mitochondrial biology by placing NLRP3-associated signalling within the context of physiological metabolic adaptation during implantation, rather than exclusively within the setting of inflammatory activation.

Mitochondrial remodelling is particularly relevant to embryo implantation, a process that requires endometrial cells to adapt their metabolic state while acquiring new structural and functional properties [61–64] . The decidual response involves coordinated changes in energy metabolism, redox regulation, biosynthetic activity and the expression of developmental regulators [33–37] . Our results suggest that NLRP3 activity is associated with this broader adaptive programme. Pharmacological inhibition of NLRP3 altered the expression of multiple decidualization-associated genes, including *Hoxa10*, *Wnt4*, *Msx1* and *Msx2*, and was accompanied by increased TWIST2 and reduced STAT3 immunoreactivity. Interestingly the changes associated with stromal cell differentiation, ECM remodelling and angiogenesis involved in decidualization were also altered. These molecular changes occurred alongside conspicuous differences in uterine histology, with MCC950-treated animals exhibiting impaired embryo implantation and less pronounced decidual transformation. Importantly, the response was not characterized by uniform suppression of all decidualization markers. Instead, individual genes and proteins changed in different directions, consistent with disruption of a coordinated differentiation programme rather than simple failure of decidualization. Consistent with these molecular and histological changes, we also observed that in response to MCC950 treatment, almost 50 % of embryos failed to implant. We therefore propose that NLRP3-associated mitochondrial adaptation may contribute to the cellular state required for successful implantation and decidualization.

The non-uniform changes in decidualization-associated markers also raise the possibility that NLRP3-related responses differ between endometrial cell states. We and others have reported that decidual stromal cells are heterogeneous, and their transcriptional programmes vary with differentiation state, inflammatory activity and their position within the maternal–fetal interface. As demonstrated previously [10, 13, 47, 65] UMAP of the IGFBP6 positive decidual stromal cells revealed 3 broad clusters (ds1, ds2 and ds3). The *NLRP3*-associated mitochondrial gene signature was differentially represented across the cell clusters, with the highest module score in the ds2 population. Interestingly the ds2 cluster is associated with an inflammatory decidual stromal state [10] . This observation suggests NLRP3 activity is enriched in a particular cellular state in which inflammatory signalling and metabolic adaptation coexist. Such a model provides a possible explanation for why inhibition of NLRP3 does not uniformly alter all decidualization markers. Different stromal populations may engage distinct combinations of metabolic and developmental programmes, with some states being more dependent on NLRP3-associated activity than others. These results highlight the importance of considering decidual heterogeneity when interpreting the relationship between innate immune signalling and endometrial differentiation.

Finally, the human endometrial transcriptomic analyses provide a clinical context for these findings. Recurrent implantation failure is associated with endometrial stromal cell defect and these cells have defective decidual response and a hyper inflammatory response [66, 67]. We observed reduced NLRP3 mRNA expression in the endometrium of women with recurrent implantation failure. This was also accompanied by altered expression of genes comprising the NLRP3-associated mitochondrial signature. These observations are consistent with the possibility that disrupted coordination between innate immune signalling and mitochondrial adaptation is associated with impaired endometrial function in RIF. The human findings are particularly relevant when considered alongside the mouse experiments, in which pharmacological inhibition of NLRP3 was accompanied by altered mitochondrial-associated transcriptional programmes and defective progression of implantation and decidual transformation. The convergence of the experimental and human findings provides a rationale for further investigation of NLRP3-associated metabolic programmes in implantation disorders.

## Conclusion

This study expands the physiological context in which NLRP3 may function during embryo implantation. By identifying its selective enrichment in decidualized stromal cells, demonstrating transcriptomic remodelling following pharmacological inhibition, and linking these changes to mitochondrial respiratory and antioxidant responses, we propose a role for NLRP3 in coordinating metabolic adaptation with the developmental programmes of implantation and decidualization. The altered representation of the associated mitochondrial signature in human decidual stromal cell states and its disruption in RIF further suggest that this relationship has relevance beyond the mouse model. These findings support a framework in which innate immune signalling, mitochondrial adaptation and stromal differentiation are interconnected components of the endometrial response required for successful implantation. Understanding how these processes are coordinated may reveal previously underappreciated mechanisms underlying endometrial dysfunction and recurrent implantation failure.

## Declarations

### Data availability

RNA-seq data generated in this study are available at INRP000593 (https://ibdc.dbt.gov.in/inda/completeStudyDetailsById?studyid=INRP000593). The following publicly available datasets were re-analyzed in this study: E-MTAB-6678, PRJNA273001, PRJNA314429, PRJNA342633, PRJNA384963 and PRJNA417762

## Authors’ contributions

BN, RS and DM conceptualized the idea. BN, RS, SA and RR performed the experiments. BN, RS, SS, SP and RP did data analysis. DM and BN drafted the paper. All the authors critically revised the paper and accepted the final version of the manuscript. All authors agree to be accountable for all aspects of the work.

## Acknowledgements

The study bears the NIRRCH ID: OA/2/11-2026. We declare that ChatGPT-5.6, under the supervision and input of the authors was used for language editing in this manuscript.

## References

[1] Sharma S, Godbole G, Modi D. Decidual Control of Trophoblast Invasion. American Journal of Reproductive Immunology 2016;75:341–50. 10.1111/AJI.12466,.

[2] Muter J, Kong CS, Nebot MT, Tryfonos M, Vrljicak P, Brighton PJ, et al. Stalling of the endometrial decidual reaction determines the recurrence risk of miscarriage. Sci Adv 2025;11:1988. 10.1126/SCIADV.ADV1988.

[3] Muter J, Lynch VJ, McCoy RC, Brosens JJ. Human embryo implantation. Development 2023;150. 10.1242/DEV.201507.

[4] Ashary N, Tiwari A, Modi D. Embryo Implantation: War in times of love. Endocrinology 2018;159:1188–98. 10.1210/EN.2017-03082,.

[5] Karimi S, Baharaghdam S, Danaii S, Yousefi M. Embryo-maternal cross-talk: key players in successful implantation and live birth rates. Reprod Biol Endocrinol 2025;23. 10.1186/S12958-025-01477-X.

[6] Ponsankaran R, Suresh S, Modi D, Shyamal S. Non-coding RNA regulating endometrial receptivity and its dysfunctions: a narrative review. Reproductive Biology and Endocrinology 2026 2026. 10.1186/S12958-026-01596-Z.

[7] Negi B, Ponsankaran R, Shyamal S, Modi D. Circulating markers for endometrial receptivity: current status and future prospects. Proceedings of the Indian National Science Academy 2025 91:4 2025;91:1160–71. 10.1007/S43538-025-00614-9.

[8] Mor G, Cardenas I, Abrahams V, Guller S. Inflammation and pregnancy: the role of the immune system at the implantation site. Ann N Y Acad Sci 2011;1221:80–7. 10.1111/J.1749-6632.2010.05938.X.

[9] Griffith OW, Chavan AR, Protopapas S, Maziarz J, Romero R, Wagner GP. Embryo implantation evolved from an ancestral inflammatory attachment reaction. Proc Natl Acad Sci U S A 2017;114:E6566–75. 10.1073/PNAS.1701129114,.

[10] Sharma R, Negi B, Ponsankaran R, Patil S, Godbole G, Mishra A, et al. Temporal control of decidual inflammation by HOXA10 is essential for implantation and its dysregulation is associated with early pregnancy loss. Life Sci 2026;386. 10.1016/j.lfs.2025.124159.

[11] Muter J, Kong CS, Brosens JJ. The Role of Decidual Subpopulations in Implantation, Menstruation and Miscarriage. Frontiers in Reproductive Health 2021;3. 10.3389/FRPH.2021.804921.

[12] Dudley JS, Renfree MB, Wagner GP, Griffith OW. The extension of mammalian pregnancy required taming inflammation: Independent evolution of extended placentation in the tammar wallaby. Proc Natl Acad Sci U S A 2024;121. 10.1073/pnas.2310047121.

[13] Bao S, Chen Z, Qin D, Xu H, Deng X, Zhang R, et al. Single-cell profiling reveals mechanisms of uncontrolled inflammation and glycolysis in decidual stromal cell subtypes in recurrent miscarriage. Human Reproduction 2023;38:57–74. 10.1093/HUMREP/DEAC240,.

[14] Cheng S Bin, Nakashima A, Huber WJ, Davis S, Banerjee S, Huang Z, et al. Pyroptosis is a critical inflammatory pathway in the placenta from early onset preeclampsia and in human trophoblasts exposed to hypoxia and endoplasmic reticulum stressors. Cell Death Dis 2019;10. 10.1038/S41419-019-2162-4,.

[15] Soczewski E, Grasso E, Gallino L, Hauk V, Fernández L, Gori S, et al. Immunoregulation of the decidualization program: Focus on the endoplasmic reticulum stress. Reproduction 2020;159:R203–11. 10.1530/REP-19-0391,.

[16] Mukherjee N, Sharma R, Modi D. Immune alterations in recurrent implantation failure. Am J Reprod Immunol 2023;89. 10.1111/AJI.13563.

[17] Yang L, Semmes EC, Ovies C, Megli C, Permar S, Gilner JB, et al. Innate immune signaling in trophoblast and decidua organoids defines differential antiviral defenses at the maternal-fetal interface. Elife 2022;11. 10.7554/ELIFE.79794.

[18] Gurung S, Greening DW, Rai A, Poh QH, Evans J, Salamonsen LA. The proteomes of endometrial stromal cell-derived extracellular vesicles following a decidualizing stimulus define the cells’ potential for decidualization success. Mol Hum Reprod 2021;27:1–17. 10.1093/MOLEHR/GAAB057.

[19] Swanson K V., Deng M, Ting JPY. The NLRP3 inflammasome: molecular activation and regulation to therapeutics. Nat Rev Immunol 2019;19:477–89. 10.1038/S41577-019-0165-0;SUBJMETA.

[20] Pinzón-Fernández MV, Saavedra-Torres JS, López Garzón NA, Pachon-Bueno JS, Tamayo-Giraldo FJ, Rojas Gomez MC, et al. NLRP3 and beyond: inflammasomes as central cellular hub and emerging therapeutic target in inflammation and disease. Front Immunol 2025;16:1624770. 10.3389/FIMMU.2025.1624770/FULL.

[21] Liu D, Zhou C, Wang X, Luo Z, Xu R, Huo S, et al. Nucleotide metabolic rewiring enables NLRP3 inflammasome hyperactivation in obesity. Science (1979) 2026;391. 10.1126/SCIENCE.ADQ9006;WEBSITE:WEBSITE:AAAS-SITE;JOURNAL:JOURNAL:SCIENCE;WGROUP:STRING:PUBLICATION.

[22] Hu H, Wang S, Chen C. Pathophysiological role and potential drug target of NLRP3 inflammasome in the metabolic disorders. Cell Signal 2024;122:111320. 10.1016/J.CELLSIG.2024.111320.

[23] La Russa D, Bossio S, La Russa A, Di Dio M, Pellegrino D, Perri A. The NLRP3 Inflammasome Across the AKI-AKD-CKD Continuum: Mitochondrial, Epigenetic and Endocrine-Metabolic Regulation. Int J Mol Sci 2026;27:9176. 10.3390/IJMS27209176.

[24] Lu W, Yan J. Redox signaling fidelity in immunosenescence and inflammaging: from oxidative stress to precision immune geroscience. Front Immunol 2026;17:1–16. 10.3389/FIMMU.2026.1908166.

[25] Mehto S, Jena KK, Nath P, Chauhan S, Kolapalli SP, Das SK, et al. The Crohn’s Disease Risk Factor IRGM Limits NLRP3 Inflammasome Activation by Impeding Its Assembly and by Mediating Its Selective Autophagy. Mol Cell 2019;73:429. 10.1016/J.MOLCEL.2018.11.018.

[26] Murakami M, Osuka S, Muraoka A, Hayashi S, Bayasula, Kasahara Y, et al. Effectiveness of NLRP3 Inhibitor as a Non-Hormonal Treatment for ovarian endometriosis. Reproductive Biology and Endocrinology 2022;20. 10.1186/S12958-022-00924-3,.

[27] Balci CN, Acar N. NLRP3 inflammasome pathway, the hidden balance in pregnancy: A comprehensive review. J Reprod Immunol 2024;161. 10.1016/j.jri.2023.104173.

[28] D’Ippolito S, Tersigni C, Marana R, Di Nicuolo F, Gaglione R, Rossi ED, et al. Inflammosome in the human endometrium: further step in the evaluation of the “maternal side.” Fertil Steril 2016;105:111–118.e4. 10.1016/J.FERTNSTERT.2015.09.027.

[29] Gajbhiye RK. Endometriosis and inflammatory immune responses: Indian experience. Am J Reprod Immunol 2023;89. 10.1111/AJI.13590.

[30] Balci CN, Golal E, Aslan MA, Acar N. NLRP3 inflammasome inhibition by MCC950 reduces embryo implantation during early pregnancy in mice. Immunopharmacol Immunotoxicol 2025;47:1–13. 10.1080/08923973.2025.2563246.

[31] Cheng X, Zhang Y, Ma J, Wang S, Ma R, Ge X, et al. NLRP3 promotes endometrial receptivity by inducing epithelial-mesenchymal transition of the endometrial epithelium. Mol Hum Reprod 2021;27:1–13. 10.1093/MOLEHR/GAAB056,.

[32] Ashary N, Sharma R, Patil S, Shyamal S, Mishra A, Modi D. Loss of HOXA10 activates NLRP3 for epithelial plasticity and pyroptosis in endometrium during embryo implantation. Reproduction 2026;171. 10.1093/REPROD/XAAF007.

[33] Dalla Torre M, Pittari D, Boletta A, Cassina L, Sitia R, Anelli T. Mitochondria remodeling during endometrial stromal cell decidualization. Life Sci Alliance 2024;7. 10.26508/LSA.202402627.

[34] Zhang Y, Hu M, Shao LR, Lu L, Han J, Guo T, et al. Mitochondrial AR overactivation coupled with uterine decidual mitochondrial defects in PCOS-associated pregnancy loss. J Endocrinol 2026;268. 10.1530/JOE-25-0287.

[35] Li F-F, Chen X-Y, Xu J-Q, Chen E-X, Fu L-J, Feng Q, et al. HMGB1 modulates decidualization through PPARGC1A and mitochondrial bioenergetics. Biol Reprod 2026;115. 10.1093/BIOLRE/IOAG163.

[36] Mizuno Y, Tamaru S, Tochigi H, Sato T, Kishi M, Ohtake A, et al. Decidualized Endometrial Stromal Cells Promote Mitochondrial Beta-Oxidation to Produce the Octanoic Acid Required for Implantation. Biomolecules 2024;14. 10.3390/BIOM14081014.

[37] Xiong M, Li L, Wen L, Zhao A. Decidual stromal cell–derived exosomes deliver miR-22- 5p_R-1 to suppress trophoblast metabolic switching from mitochondrial respiration to glycolysis by targeting PDK4 in unexplained recurrent spontaneous abortion. Placenta 2024;153:1–21. 10.1016/j.placenta.2024.05.131.

[38] He W, Zhao Y, Yin L, Du Q, Ren W, Mao L, et al. The transcription factor XBP1 regulates mitochondrial remodel and autophagy in spontaneous abortion. Int Immunopharmacol 2025;152. 10.1016/j.intimp.2025.114398.

[39] Nath P, Jena KK, Mehto S, Chauhan NR, Sahu R, Dhar K, et al. IRGM links autoimmunity to autophagy. Autophagy 2021;17:578–80. 10.1080/15548627.2020.1810920.

[40] Ashary N, Suresh S, Bhide A, Shyamal S, N P, Patil S, et al. HOXA10-TWIST2 antagonism drives partial epithelial-to-mesenchymal transition for embryo implantation. Cell Death Discovery 2025 11:1 2025;11:516-. 10.1038/s41420-025-02799-w.

[41] Karnewar S, Nguyen TA, Ozawa K, Huang W, Varli O, Morello M, et al. Inflammasome inhibition in myocardial infarction reduces early reperfusion injury and suppresses systemic plaque activation. Atherosclerosis 2026;420. 10.1016/j.atherosclerosis.2026.121848.

[42] Kamat PK, Khan MB, Siddiqui S, Dua AD, Divekar S, David H, et al. Therapeutic Potential of NLRP3 Inhibitor MCC950 in Aging Mice Stroke Outcomes. Transl Stroke Res 2026;17. 10.1007/S12975-026-01491-0.

[43] Mishra A, Modi D, Mishra A, Modi D. Dynamics of HOXA10 expression in ectopic endometrium of a mouse model of endometriosis. Fertility Science and Research 2023;10:195–204. 10.4103/FSR.FSR_39_23.

[44] Godbole G, Suman P, Malik A, Galvankar M, Joshi N, Fazleabas A, et al. Decrease in expression of HOXA10 in the decidua after embryo implantation promotes trophoblast invasion. Endocrinology 2017;158:2618–33. 10.1210/EN.2017-00032,.

[45] Godbole G, Modi D. Regulation of decidualization, interleukin-11 and interleukin-15 by homeobox A 10 in endometrial stromal cells. J Reprod Immunol 2010;85:130–9. 10.1016/j.jri.2010.03.003.

[46] Spinazzi M, Casarin A, Pertegato V, Salviati L, Angelini C. Assessment of mitochondrial respiratory chain enzymatic activities on tissues and cultured cells. Nat Protoc 2012;7:1235–46. 10.1038/NPROT.2012.058.

[47] Vento-Tormo R, Efremova M, Botting RA, Turco MY, Vento-Tormo M, Meyer KB, et al. Single-cell reconstruction of the early maternal–fetal interface in humans. Nature 2018;563:347–53. 10.1038/s41586-018-0698-6.

[48] Suhorutshenko M, Kukushkina V, Velthut-Meikas A, Altmäe S, Peters M, Mägi R, et al. Endometrial receptivity revisited: endometrial transcriptome adjusted for tissue cellular heterogeneity. Human Reproduction 2018;33:2074–86. 10.1093/HUMREP/DEY301.

[49] Lucas ES, Dyer NP, Murakami K, Hou Lee Y, Chan YW, Grimaldi G, et al. Loss of Endometrial Plasticity in Recurrent Pregnancy Loss. Stem Cells 2016;34:346–56. 10.1002/STEM.2222.

[50] Rekker K, Altmäe S, Suhorutshenko M, Peters M, Martinez-Blanch JF, Codoñer FM, et al. A Two-Cohort RNA-seq Study Reveals Changes in Endometrial and Blood miRNome in Fertile and Infertile Women. Genes 2018, Vol 9, Page 574 2018;9:574. 10.3390/GENES9120574.

[51] Sigurgeirsson B, Åmark H, Jemt A, Ujvari D, Westgren M, Lundeberg J, et al. Comprehensive RNA sequencing of healthy human endometrium at two time points of the menstrual cycle. Biol Reprod 2017;96:24–33. 10.1095/BIOLREPROD.116.142547.

[52] Huang J, Qin H, Yang Y, Chen X, Zhang J, Laird S, et al. A comparison of transcriptomic profiles in endometrium during window of implantation between women with unexplained recurrent implantation failure and recurrent miscarriage. Reproduction 2017;153:749–58. 10.1530/REP-16-0574.

[53] Batool I, Kausar R, Qamar MS. Interferon tau in ruminant reproduction: Mechanisms of maternal recognition of pregnancy and implications for fertility enhancement. Cytokine 2025;196. 10.1016/j.cyto.2025.157035.

[54] Liu H, Wang C, Shang C, Liu S, Li Z, Jin Y, et al. Interferon-tau-induced IFI6 sustains bovine endometrial epithelial cell proliferation by activating AP-1 via the JAK-STAT signaling pathway†. Biol Reprod 2026;114:598–609. 10.1093/BIOLRE/IOAF271.

[55] Padmanabhan RA, Zyju DP, Subramaniam AG, Nautiyal J, Laloraya M. Son of sevenless 1 (SOS1), the RasGEF, interacts with ERα and STAT3 during embryo implantation. J Mol Endocrinol 2022;70. 10.1530/JME-22-0089.

[56] Lou Y, Pinel L, Dufort D. Uterine WNTS modulates fibronectin binding activity required for blastocyst attachment through the WNT/CA2+ signaling pathway in mice. Reprod Biol Endocrinol 2023;21. 10.1186/S12958-023-01135-0.

[57] Xu Y, Murphy S. Deconstructing the Master Switch: Advances in Direct NLRP3 Inhibition. Pharmaceuticals (Basel) 2026;19. 10.3390/PH19071104.

[58] Sharma C, Sharma S, Gupta S. Pharmacological control of inflammation via innate immune memory manipulation. Curr Opin Pharmacol 2026;91. 10.1016/j.coph.2026.102675.

[59] Bhattacharya P, Saraf S, Karmarkar G, Barik A, Ghosh B, Kumari A, et al. Pharmacological inhibition of calcium channel modulates NF-κB-NLRP3 inflammasome axis and alters post-stroke innate immunity. Neurosci Lett 2026;879. 10.1016/j.neulet.2026.138608.

[60] Kumari G, Kumar A, Muduli R, Das M, Bhowmik P, Singha B, et al. β-catenin-driven innate and metabolic reprograming in macrophages fuel T-cell-dependent inflammation in Toxoplasma gondii infection: implications for therapeutic intervention. Cell Death Dis 2026;17. 10.1038/S41419-026-08953-1.

[61] Imran M, Sachdeva G, Menon S, Das D, Davuluri S, Acharya K, et al. Therapeutic metformin concentrations positively regulate proliferation in endometrial epithelial cells via mTOR activation and augmented mitochondrial strength. Can J Physiol Pharmacol 2023;101:52–64. 10.1139/CJPP-2022-0307.

[62] Rajendran R, Singhania S, Suthar A, Metkari S, Patel V, Chaudhari U, et al. HMGB1- induced perturbations in the uterine immune microenvironment and implantation failure in rats. Reproduction 2026;171. 10.1093/REPROD/XAAG046.

[63] Verma RK, Sarkar S, Sankhwar PL, Tripathi S, Chaubey P, Jha RK. A small GTPase, RHOH, is upregulated in the uterus during miscarriage in human and mouse model. Placenta 2026;182:354–67. 10.1016/j.placenta.2026.07.002.

[64] Ashary N, Laheri S, Modi D. Homeobox genes in endometrium: From development to decidualization. International Journal of Developmental Biology 2020;64:237–47. 10.1387/IJDB.190120DM,.

[65] Wang C, Zhou Y, Wang Y, Guha TK, Luo Z, Mustafaraj A, et al. Single-cell spatiotemporal dissection of the human maternal–fetal interface. Nature 2026;653:167. 10.1038/S41586-026-10316-X.

[66] Cao D, Liu Y, Cheng Y, Wang J, Zhang B, Zhai Y, et al. Time-series single-cell transcriptomic profiling of luteal-phase endometrium uncovers dynamic characteristics and its dysregulation in recurrent implantation failures. Nature Communications 2024 16:1 2025;16:137-. 10.1038/s41467-024-55419-z.

[67] Castagnola L, Materazzi L, Paparini D, Schafir A, Irigoyen M, Grasso E, et al. Altered IRE1α-Dependent Decidual Programming Links Impaired Inflammation and Angiogenesis in Recurrent Implantation Failure. Biology (Basel) 2026;15. 10.3390/BIOLOGY15191693.

