## Supplementary Figures for "NLRP3 links mitochondrial metabolic adaptation to endometrial decidualization and is dysregulated in recurrent implantation failure"

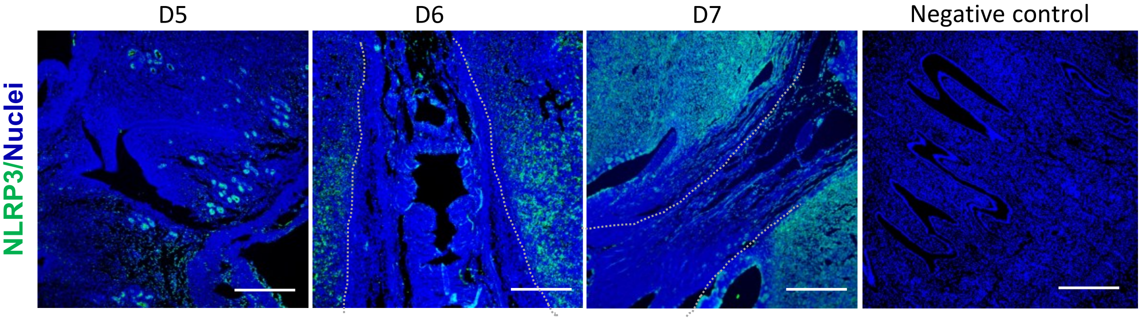


**Supplementary Figure S1. NLRP3 expression at inter-implantation sites during early pregnancy.**

Immunolocalization of NLRP3 in the endometrium at inter-implantation sites on gestational days 5-7. The negative control is a section processed without the primary antibody. Scale bar, 50 μm.

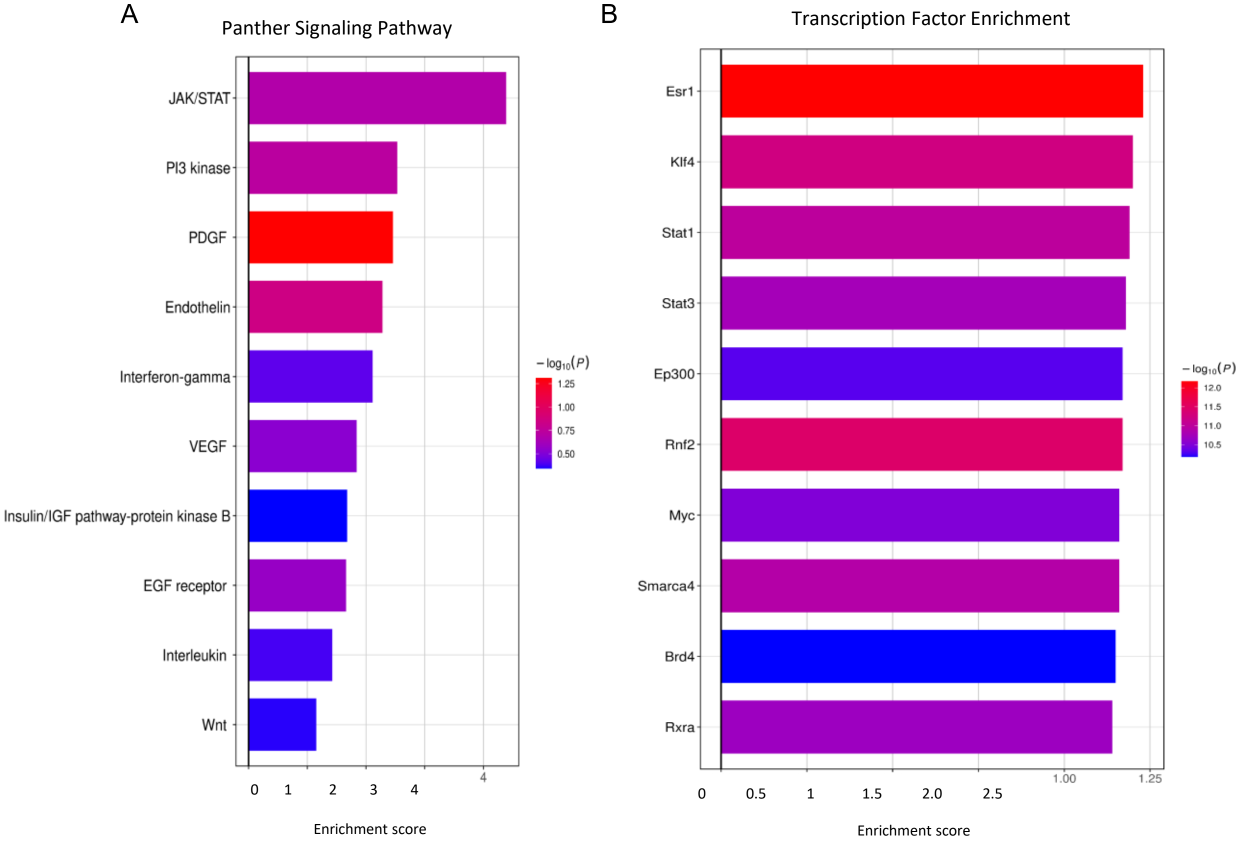


**Supplementary Figure S2. Panther pathway and transcription-factor enrichment following MCC950 treatment.**

A. Panther signalling pathways enriched among genes differentially expressed in response to MCC950 treatment in pregnant mice during implantation. B. Transcription factors enriched among the differentially expressed genes. n = 3.

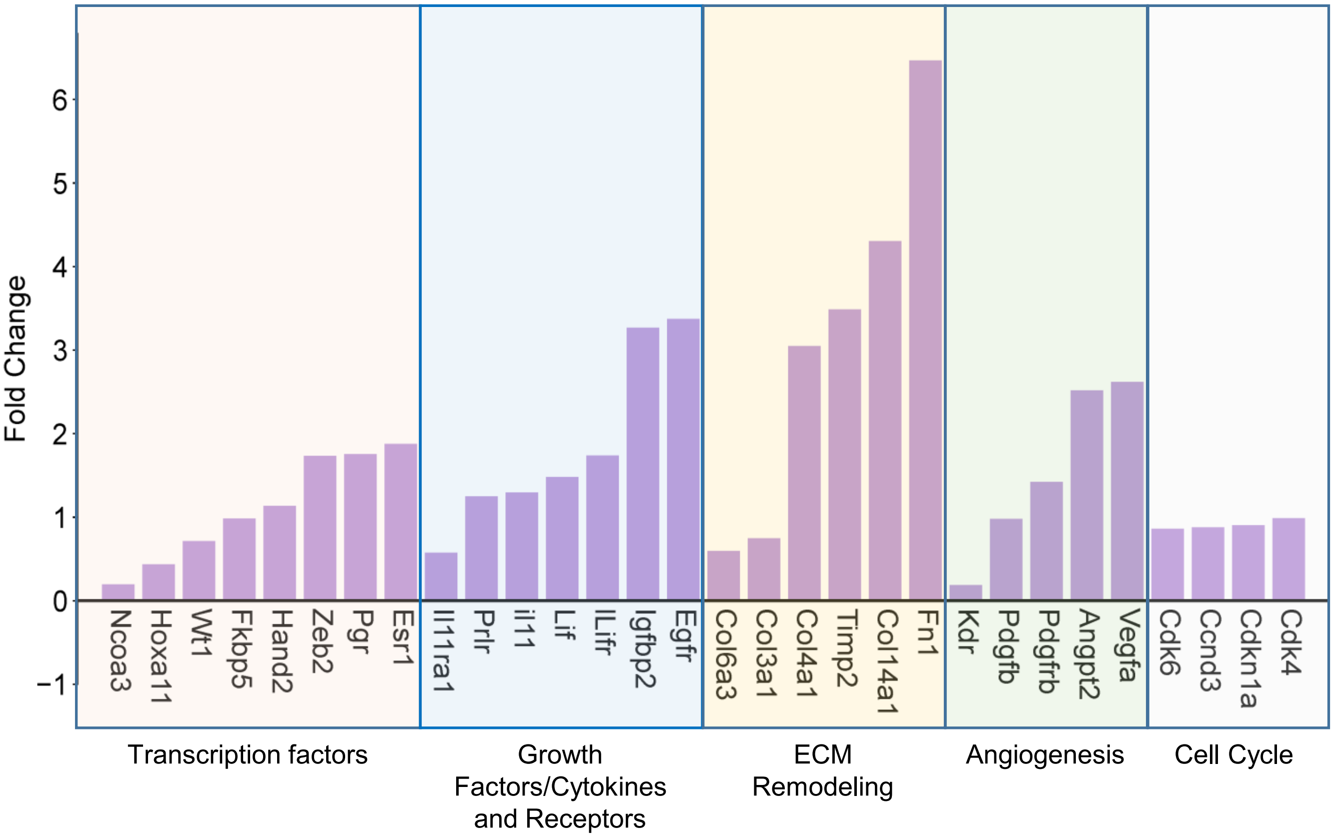


**Supplementary Figure S3. Expression of decidualization related genes in response to MCC950 treatment on day 5 of pregnancy.**

The data are fold change of TPM values obtained from RNA-seq of control and MCC950 treated (n=3 animals per group).
