## Supplementary Tables for "NLRP3 links mitochondrial metabolic adaptation to endometrial decidualization and is dysregulated in recurrent implantation failure"

| **Gene Name** | **Primer sequence (5’-3’)** | **Annealing Temperature (°C)** | **Product Size (bp)** |
| --- | --- | --- | --- |
| *Nlrp3* | F 5’ ACTAAGAGCAGCACGGTACG 3’  R 5’ CCTTTGGAACTGCCTTGACTC 3’ | 58 | 200 |
| *Hoxa10* | F 5’ ACTAAGAGCAGCACGGTACG 3’  R 5’ CCTTTGGAACTGCCTTGACTC 3’ | 58 | 200 |
| *Msx1* | F 5’ TCTCGGCCATTTCTCAGTCG 3’  R 5’ GGGACTCAGCCGTCTGGC 3’ | 60 | 145 |
| *Msx2* | F 5’ CTCTCGTCAAGCCCTTCGAG 3’  R 5’ CTCATATGTCTGGGCGGCG 3’ | 60 | 109 |
| *Wnt4* | F 5’ TGGACTCCCTCCCTGTCTTTGGGA 3’  R 5’ TCCTGACCACTGGAAGCCCTGTG 3’ | 64 | 188 |
| *18S* | F 5’ GGAGAGGGAGCCTGAGAAAC 3’  R 5’ CCTCCAATGGATCCTCGTTA 3 | 60 | 180 |

Supplementary Table 1: RT-qPCR Primers used in the present study

Supplementary Table 2: List of antibodies and their optimized dilutions used in this study

| **Primary Antibody** | **Source** | **Catalogue No.** | **Dilution** |
| --- | --- | --- | --- |
| NLRP3 | ABclonal | A5652 | 1:100 (IF)/1:500 (WB) |
| SOD1 | Santa Cruz Biotechnology | sc-11407 | 1:100 |
| SOD2 | Santa Cruz Biotechnology | sc-30080 | 1:100 |
| TWIST2 | Novus Biologicals | NBP2-56209 | 1:100 |
| STAT3 | Santa Cruz Biotechnology | sc-482 | 1:25 |
| β-actin | Santa Cruz Biotechnology | Sc-4778 | 1:1000 |
| Goat anti-mouse IgG (H+L) secondary antibody | Jackson Immuno Research | 115-035-166 | 1:7000 |
| HRP- goat anti-rabbit secondary antibody | ABclonal | AS014 | 1:10000 |

Note:

IF: Immunoflurescence

WB: Western Blot
